# Exploratory Urinary Proteomic Profiling of Young Adults with Probable Internet Gaming Disorder

**DOI:** 10.64898/2026.12.15.774439

**Authors:** Xuanzhen Pan, Yongtao Liu, Minhui Yang, Youhe Gao

## Abstract

**Background and aims:** Internet Gaming Disorder (IGD) is listed in DSM-5 as a condition for further study and is recognized as Gaming Disorder in ICD-11. Current research lacks non-invasive biomarkers for early identification of high-risk individuals. Our study aimed to explore the urinary proteome of young adults with probable IGD (pIGD) and to dig out candidate proteins.

**Methods:** Urine samples were collected from 14 young male adults meeting criteria for pIGD (Internet Addiction Test score ≥ 60 and daily gaming time of 7–9 hours) and 15 age-similar male controls with regular daily routines. Urinary proteome was quantified by label-free data-independent acquisition (DIA) mass spectrometry. Differential proteins were identified and subjected to functional enrichment and co-expression analyses.

**Results:** A total of 2,281 protein groups were quantified. Differential analysis identified 437 candidate proteins (370 upregulated, 67 downregulated). Upregulated proteins were significantly enriched in extracellular matrix organization, Wnt signaling, and axon guidance pathways. All three trefoil factor family members (TFF1, TFF2, and TFF3) were coordinately upregulated. A core five-protein panel and an extended eight-protein panel achieved internal cross-validated AUCs of 0.886 and 0.929, respectively.

**Discussion and conclusions:** The urinary proteome of pIGD individuals shows significant changes involving neuroimmune, extracellular matrix, and gut–brain axis-related pathways. These findings provide the first urinary proteomic characterization of IGD and propose candidate biomarkers with hypothesis-generating value. However, the modest sample size and the lack of a full DSM-5/ICD-11 clinical assessment limited the generalizability of the study findings. Before considering clinical application, larger-scale, independent studies with rigorous diagnostic evaluation are needed.

## Introduction

Internet Gaming Disorder (IGD) was included in Section III of the Diagnostic and Statistical Manual of Mental Disorders, Fifth Edition (DSM-5) in 2013 as a condition warranting further study [1]. It was later formally recognized as Gaming Disorder in the International Classification of Diseases, 11th Revision (ICD-11) [2]. Global prevalence estimates are approximately 3%, while rates among Chinese adolescents have been reported at around 10% [3,4]. Individuals meeting criteria for IGD typically show impaired control over gaming, persistent use despite negative consequences, and significant functional impairment in academic, occupational, or social domains. Comorbid depression, anxiety, and attention problems are common [5].

Neuroimaging studies have demonstrated that IGD is associated with measurable alterations in brain circuits involved in reward processing and cognitive control. These include disrupted connectivity between the ventral striatum and prefrontal regions, as well as imbalances between subcortical reward networks and cortical executive-control systems [6,7]. Such findings indicate that IGD involves neurobiological changes that may extend beyond the central nervous system and potentially be reflected in peripheral molecular profiles. In a recent multi-intervention functional MRI study, clinically effective self-regulation treatments for internet gaming disorder converged on a shared neural signature, a rebalancing of subcortical–cortical connectivity that was tied to gene-expression programmes linked to cellular stress and neuroplasticity [8].

Previous efforts to identify biomarkers have focused primarily on blood-based measures. Reduced plasma levels of glial cell line-derived neurotrophic factor (GDNF) and brain-derived neurotrophic factor (BDNF), altered soluble ICAM-1, and changes in specific metabolites and lipids have been reported in individuals with IGD or related conditions [9–13]. However, none of these candidates has progressed to clinical application. In addition, the invasive nature of blood sampling limits its practicality for repeated or large-scale screening.

Urine offers a completely non-invasive alternative. Recent advances in data-independent acquisition (DIA) mass spectrometry have enabled deep quantification of the urinary proteome, and urinary protein signatures have already shown promise in neurological and neurodevelopmental conditions, including Parkinson’s disease and autism spectrum disorder [14,15]. Despite this potential, the urinary proteome of individuals with excessive gaming behavior has not yet been characterized. Urinary signatures also resolve conditions beyond the urinary tract: glioma-related proteins returned toward baseline after tumor resection [16], and gut-barrier dysfunction, which is measurable along the gut–brain axis and has been linked to addictive behaviour in alcohol dependence [17], is a plausible source of systemic protein change.

In the present exploratory study, we performed label-free DIA-based urinary proteomic profiling of 14 young adults classified as having probable Internet Gaming Disorder (based on an Internet Addiction Test score ≥60 and daily gaming time of 7–9 hours) and 15 healthy controls with regular daily routines. We aimed to identify differential urinary proteins, explore the associated biological pathways, and evaluate the preliminary potential of candidate protein panels for distinguishing the two groups.

## Methods

### Sample Collection

Urine samples were collected from 14 young male adults with probable Internet Gaming Disorder (pIGD; mean age 21.14±2.44 years) and 15 male controls with regular daily routines (mean age 24.53±2.39 years). Sampling was conducted in internet cafés and participants’ homes. Inclusion in the pIGD group required an Internet Addiction Test (IAT) score of ≥ 60 [18], self-reported extreme psychological distress during periods without gaming, and a daily gaming time of 7–9 hours. Controls reported daily gaming time of less than 1 hour and IAT scores < 30. All participants provided written informed consent after receiving a clear explanation of the study aims, procedures, and potential risks. Personal information was kept strictly confidential. The study was approved by the relevant institutional review boards. No dietary or medication restrictions were imposed. Urine samples were collected and immediately stored at −80°C. Basic demographic and clinical characteristics are summarized in **Table 1**.

**Table 1.**
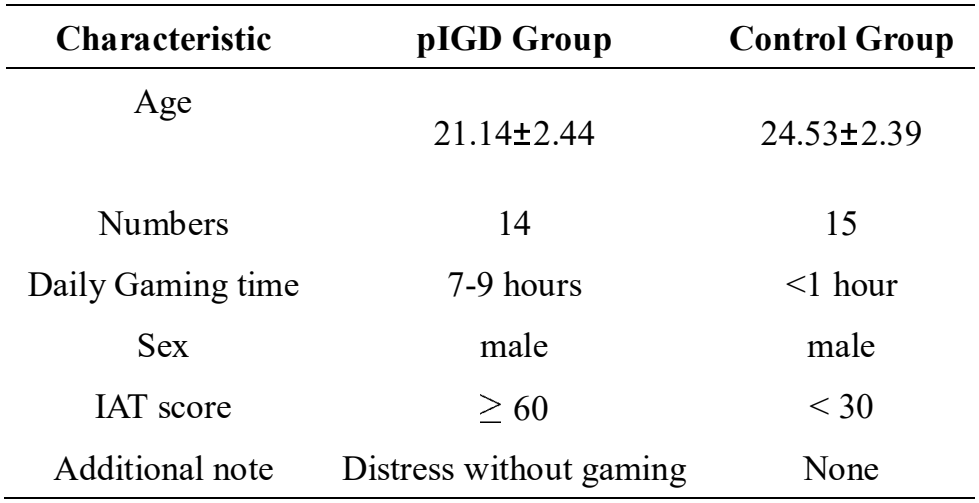
Sample information of the participants.

### Treatment of Urine Samples

After collection, urine samples were centrifuged at 3,000 × g for 30 min at 4 °C and stored at −80 °C until further processing. For protein extraction, samples were centrifuged at 12,000 × g for 30 min at 4 °C. Fifteen milliliters of urine from each participant were precipitated with five volumes of ice-cold ethanol at −20°C overnight. The resulting pellets were resuspended in lysis buffer containing 8 mol/L urea, 2 mol/L thiourea, 50 mmol/L Tris, and 25 mmol/L dithiothreitol. Protein concentrations were determined using the Bradford assay.

One hundred micrograms of protein from each sample were reduced with 20 mmol/L dithiothreitol at 37 °C for 1 h, alkylated with 50 mmol/L iodoacetamide in the dark for 45 min, and digested overnight at 37 °C with trypsin (enzyme-to-protein ratio 1:50) for 14-16h using 10 kDa molecular-weight cutoff filtration devices. Peptides were desalted with Oasis HLB cartridges, dried by vacuum centrifugation, and reconstituted in 0.1% formic acid to a final concentration of 0.5 μg/μL.

### LC-MS/MS Analysis

Peptide samples were analyzed on a Thermo EASY-nLC 1200 system coupled to an Orbitrap Fusion Lumos Tribrid mass spectrometer (Thermo Fisher Scientific, Waltham, MA, USA). An aliquot of each sample corresponding to 1 μg of peptides was loaded onto a reversed-phase C18 trap column (75 μm × 2 cm, 3 μm, 100 Å) at a flow rate of 0.55 μL/min and separated on a reversed-phase analytical column (75 μm × 250 mm, 2 μm, C18, 100 Å) with mobile phase A (0.1% formic acid) and mobile phase B (0.1% formic acid in 80% acetonitrile). Peptides were eluted over a 120-min linear gradient from 3% to 8% B (0–3 min), to 22% B (3–93 min), to 35% B (93–113 min), and to 90% B (113–120 min).

### DIA acquisition

Mass spectrometric data were acquired in DIA mode with the instrument operated in high-sensitivity mode. Full MS scans were acquired over an m/z range of 400–1200 at a resolution of 120,000, followed by DIA scans at a resolution of 30,000 using 29 variable isolation windows. The HCD collision energy was set to 35%, the AGC target to 1e5, and the maximum injection time to 50 ms.

### Data processing and statistical analysis

#### DIA-NN search

Each sample was measured in three technical replicates. 87 runs proceeded to downstream analysis. *Raw* spectra were processed with DIA-NN v2.6.1 against a deep-learning predicted spectral library, with match-between-runs (MBR) and re-analysis enabled. The library was reannotated using the *UniProt* human reviewed database (release 2026.09) plus the cRAP contaminant set; protein groups containing cRAP-tagged proteins were excluded from normalization. Precursor and protein FDR were set to 1%. Mass accuracies were fixed at 4 ppm (MS1) and 10 ppm (MS2), with a scan window radius of 7.

#### Pre-processing and differential expression

Protein-group intensities were filtered to retain only proteins detected in at least 50% of samples within each group, log_2_-transformed, and median-normalized across samples. Remaining missing values were imputed using QRILC (quantile regression with imputation of left-censored values; imputeLCMD R package). Differential expression between groups was assessed by limma (R package), with empirical Bayes moderation of standard errors; *p-values* were adjusted by the Benjamini–Hochberg procedure. Differential proteins (DPs) were defined as those meeting both criteria: a nominal *p-value* < 0.05 and an absolute log_2_ fold-change > log_2_(1.5). Because this study is exploratory and the sample size is modest, proteins reported as candidate markers but not passing FDR correction are interpreted as hypothesis-generating.

#### Functional enrichment analysis

Over-representation analysis was performed with gseapy/enrichr against GO Biological Process, Cellular Component and Molecular Function (2023), KEGG (2021) and Reactome (2022), separately for up- and down-regulated DPs, using the default Enrichr background. To identify co-regulated protein modules, a signed co-expression network was built from the Spearman correlation matrix of the 437 unique DEP genes, with edges retained when r > 0.3. Louvain community detection (resolution = 1.0, seed = 42) was run separately on the down- and up-regulated sub-networks, yielding three down-regulated modules (D1–D3) and two up-regulated modules (U1–U2). Each module was then subjected to the same hypergeometric over-representation test against the three gene set libraries, using the union of annotated genes in each library as background. Terms with adjusted *p < 0.05* were retained.

#### Sample correlation and protein annotation

Sample-level similarity was assessed by Pearson correlation on the log2-normalized DEP matrix. For each DEP, subcellular location, transmembrane topology, signal peptides, and annotated glycosylation sites were retrieved from the *UniProt*. Tissue origin and secretome class were assigned using the Human Protein Atlas (HPA; proteinatlas.tsv, release 2026), including Secretome location and RNA tissue specificity; consensus RNA tissue expression was used to identify the dominant tissue source and a tissue-specificity ratio.

#### Diagnostic performance and nested cross-validation

To minimize overfitting and information leakage, diagnostic performance was evaluated under leave-one-out cross-validation (LOOCV) in which feature selection was performed strictly within each training fold. Two panels were tested: (i) a core 5-protein panel selected afresh as the top-5 univariate AUC within each training fold; and (ii) an extended 8-protein panel consisting of 5 pre-specified core proteins plus the top-3 candidates selected from a 15-protein literature-informed pool within each training fold. Within each fold, features were standardized (z-score) and classified by logistic regression. AUCs were computed on the held-out sample only.

### Limitations on external validation

All performance estimates are internal to this single cohort (n=29) and, despite nested feature selection, may still be optimistic. Independent external cohorts with targeted proteomic assays are required before any clinical use of these candidates.

## Results

### Urinary Proteomic Profiling of the pIGD Group and Control Group

Urine samples were collected from 14 young adults with pIGD and 15 healthy controls with regular daily routines. Each sample was analyzed in three technical replicates, and the averaged values were used for downstream statistical analysis (**Figure 1**). After protein extraction and tryptic digestion, peptides were analyzed by data-independent acquisition (DIA) mass spectrometry. Raw data were processed with DIA-NN using a deep-learning-predicted spectral library, with a 1% false discovery rate applied at both the precursor and protein-group levels.

**Figure 1.**
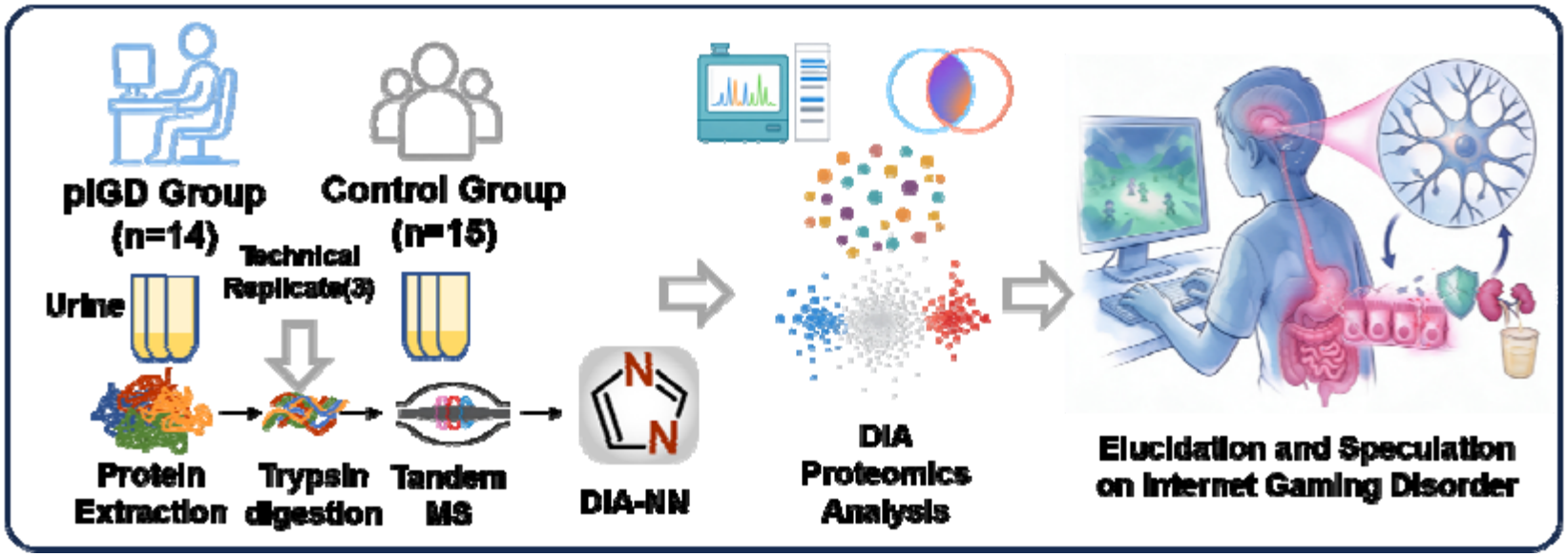
Workflow of the urinary proteomic study in pIGD.

Following filtering for protein groups detected in at least 50% of samples within each group, 2,281 protein groups were retained for analysis. The median numbers of quantified protein groups per sample were 2,120 in the pIGD group and 2,082 in the control group. After log transformation, median normalization, and missing-value imputation (Supplementary Table S1), differential expression analysis with limma identified 437 candidate differential proteins (DPs) based on a nominal *p-value* < 0.05 and |log fold change| > log (1.5). Of these, 370 proteins were upregulated, and 67 were downregulated in the probable IGD group relative to controls.

### Differential Urinary Proteins Reveal Neuroimmune and Extracellular-Matrix-Related Alterations

Sample-level Pearson correlation analysis based on the 437 DPs demonstrated high within-group reproducibility and largely distinct proteomic profiles between the pIGD group and the control group (**Figure 2A**). The volcano plot revealed a clear asymmetry, with the majority of DPs showing positive log_2_ fold changes (**Figure 2B**). Several proteins previously implicated in addiction-related or neurological processes were among the DPs, including DGCR2 [19], FZD4 [20,21], ICAM2 [22], NGFR [23], GRN [24], CPZ [25–27], TFF1/TFF2/TFF3 [28–30], CD160 [31], PGLYRP1 [32], and SLURP1 and LY6H [33]. The corresponding heatmap illustrated a predominantly coordinated upregulation pattern across samples from the pIGD group, although between-sample heterogeneity remained evident (**Figure 2C**).

**Figure 2.**
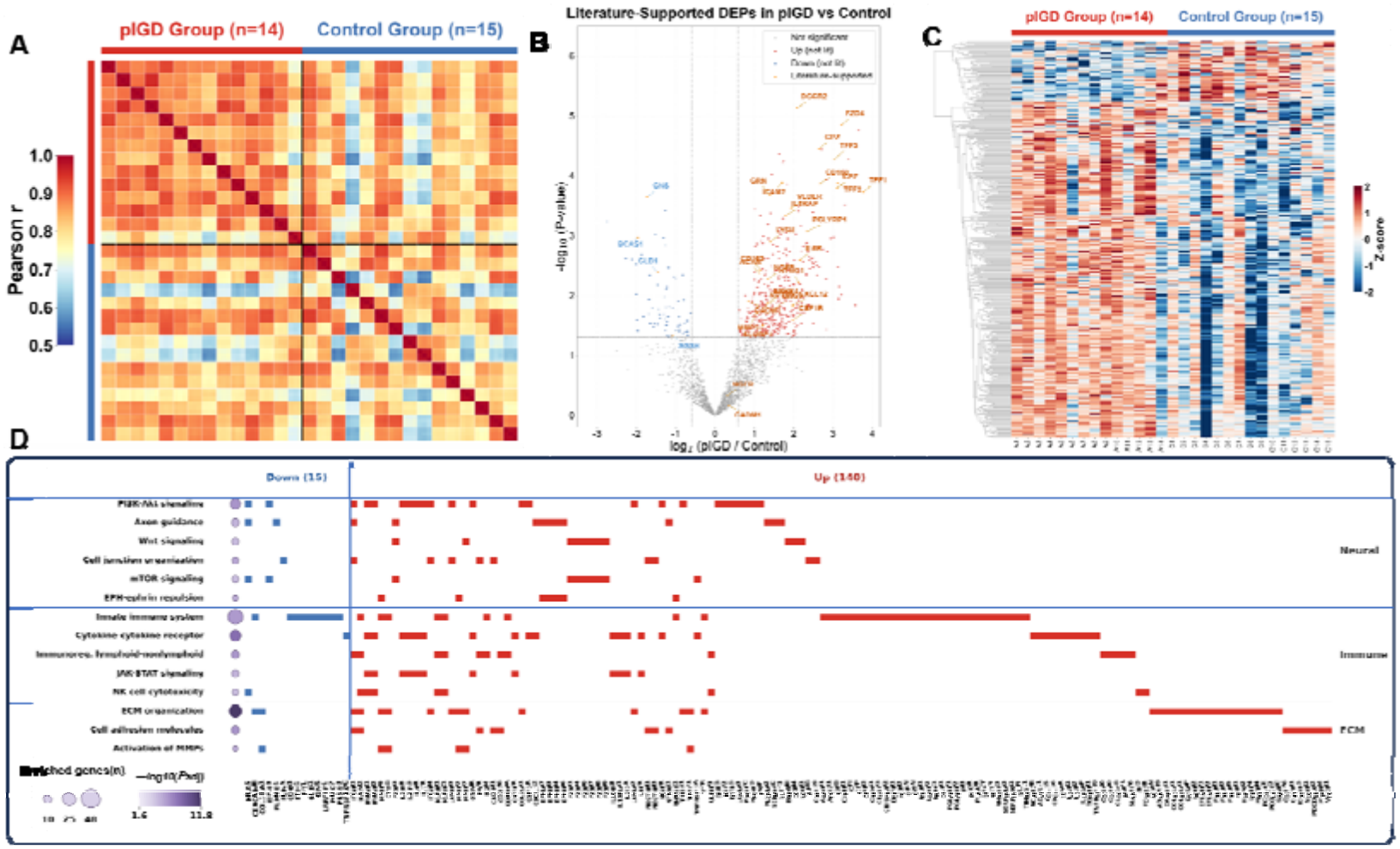
Differential protein landscape and functional enrichment in pIGD. (A) Sample-level Pearson correlation matrix based on the 437 differential proteins. Clear separation is observed between the pIGD group (n=14) and the control group (n=15), with high within-group correlation. (B) Volcano plot showing the distribution of differential proteins. Proteins with prior literature support related to addiction or neurological processes are highlighted. The plot demonstrates a predominant upregulation pattern in the pIGD group. (C) Heatmap of Z-score normalized expression values for the 437 differential proteins across all samples. Rows represent proteins and columns represent individual samples, illustrating coordinated upregulation in the majority of proteins within the pIGD group. (red indicates higher expression, blue indicates lower expression) (D) Functional enrichment analysis of differential proteins grouped into three major categories (Neural, Immune, and Extracellular Matrix). Upregulated proteins (n=140) substantially outnumbered downregulated proteins (n=15) across the enriched pathways, including PI3K–Akt signaling, axon guidance, Wnt signaling, cytokine–cytokine receptor interaction, and ECM organization.

Functional enrichment analysis organized the significant terms into three major categories: neural, immune, and extracellular matrix (ECM) (**Figure 2D**). The neural category was characterized by enrichment of PI3K–Akt signaling, axon guidance, Wnt signaling, cell-junction organization, mTOR signaling, and EPH–ephrin pathways. The immune category showed enrichment of innate immune system processes, cytokine–cytokine receptor interactions, JAK–STAT signaling, and NK-cell-related pathways. The ECM category was enriched for ECM organization, cell-adhesion molecules, and matrix metalloproteinase activation. Across these categories, upregulated proteins substantially outnumbered downregulated proteins, consistent with the overall predominance of upregulation observed in the dataset.

Unsupervised Louvain clustering of the Spearman correlation-based co-expression network partitioned the 437 DPs into five modules (**Figure 3**): three downregulated modules (D1–D3) and two upregulated modules (U1–U2). Module D1 was enriched for lysosomal function, D2 for iron sequestration and cell-death pathways, and D3 for inositol phosphate and axon-guidance signaling. On the upregulated side, module U1 captured the core neuro-immune–ECM axis (including ECM organization, Wnt signaling, PI3K–Akt, JAK–STAT, and axon guidance), whereas module U2 was dominated by platelet degranulation, complement and coagulation cascades, and interferon-related processes.

**Figure 3.**
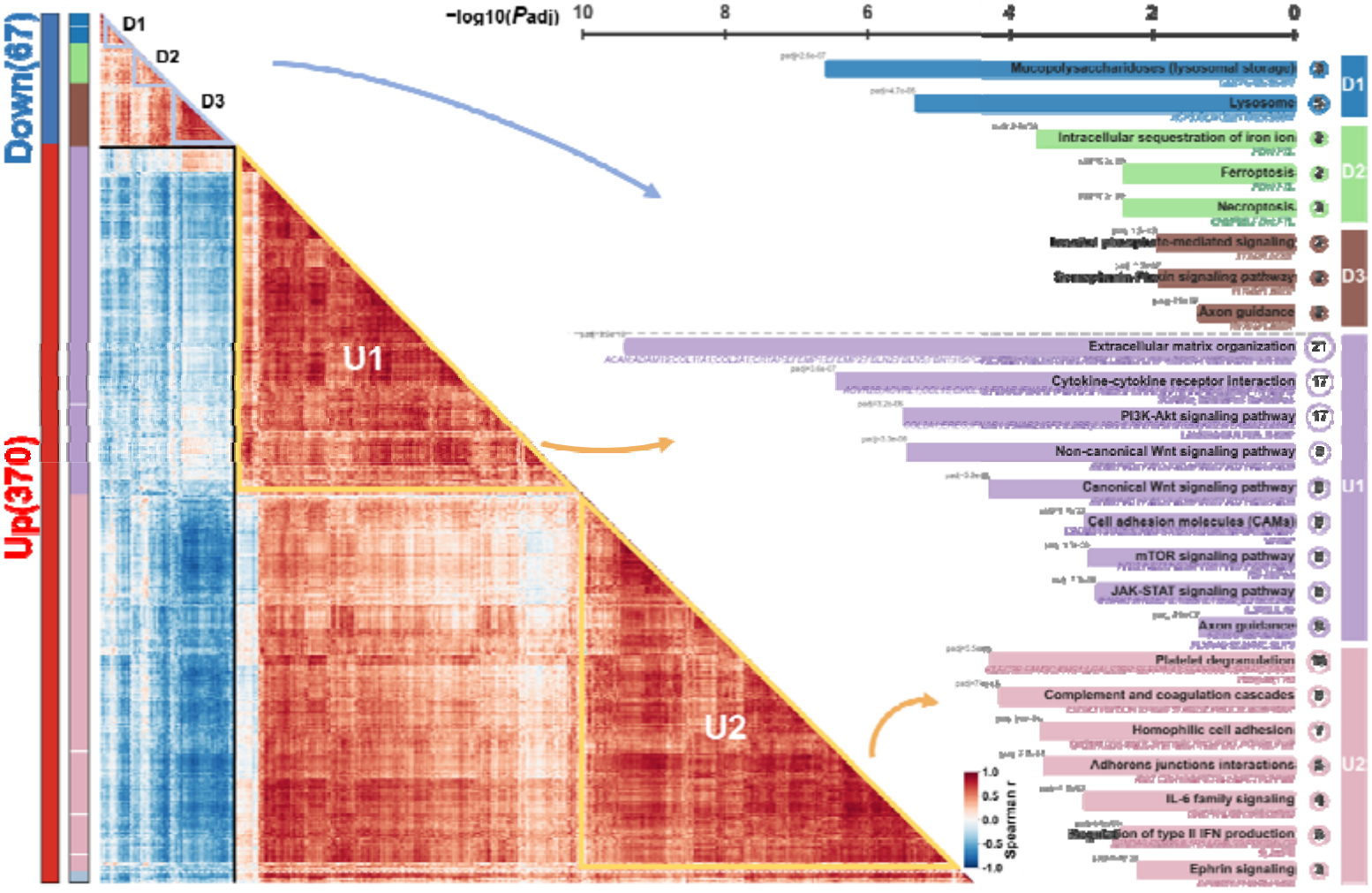
Co-expression modules and their pathway signatures. Unsupervised Louvain clustering of the Spearman correlation network partitioned the 437 differential proteins into five modules: three downregulated modules (D1–D3, totaling 67 proteins) and two upregulated modules (U1–U2, totaling 370 proteins). D1 was enriched for lysosomal storage and lysosomal function. D2 was associated with intracellular iron sequestration, ferroptosis, and necroptosis. D3 was linked to inositol phosphate-mediated signaling, semaphorin–plexin signaling, and axon guidance. U1 represented the core neuro-immune–ECM axis, showing strong enrichment in extracellular matrix organization, cytokine–cytokine receptor interaction, PI3K–Akt signaling, canonical and non-canonical Wnt signaling, cell adhesion molecules, mTOR signaling, JAK–STAT signaling, and axon guidance. U2 was dominated by platelet degranulation, complement and coagulation cascades, adherens junction interactions, IL-6 family signaling, type II interferon regulation, and ephrin signaling. The left panel displays the correlation heatmap of the modules, while the right panel shows the significantly enriched pathways with corresponding adjusted *p-values* and the number of contributing genes.

### Tissue Origins and Secretion Characteristics of the Differential Proteins

Annotation of 364 DPs assigned to major organ systems using *UniProt* and the Human Protein Atlas revealed that 117 proteins were associated with the digestive system and 57 with the brain and central nervous system (**Figure 4**). Additional DPs were linked to immune/hematologic, reproductive, cardiovascular, and endocrine tissues. Among all annotated DPs, 111 were classified as tissue- or group-enriched, 158 as tissue-enhanced, and 95 as having low tissue specificity; 180 followed the classical secretory pathway and 133 were membrane-associated, with the remainder linked to intracellular release, extracellular vesicles, or non-classical secretion. Consistent with the secretory nature of the urinary proteome, 285 DPs contained a signal peptide, and 222 were annotated as N-glycosylated. The coordinated upregulation of all three trefoil factor family members (TFF1, TFF2, and TFF3) was particularly notable and aligned with the enrichment of digestive-system-associated proteins.

**Figure 4.**
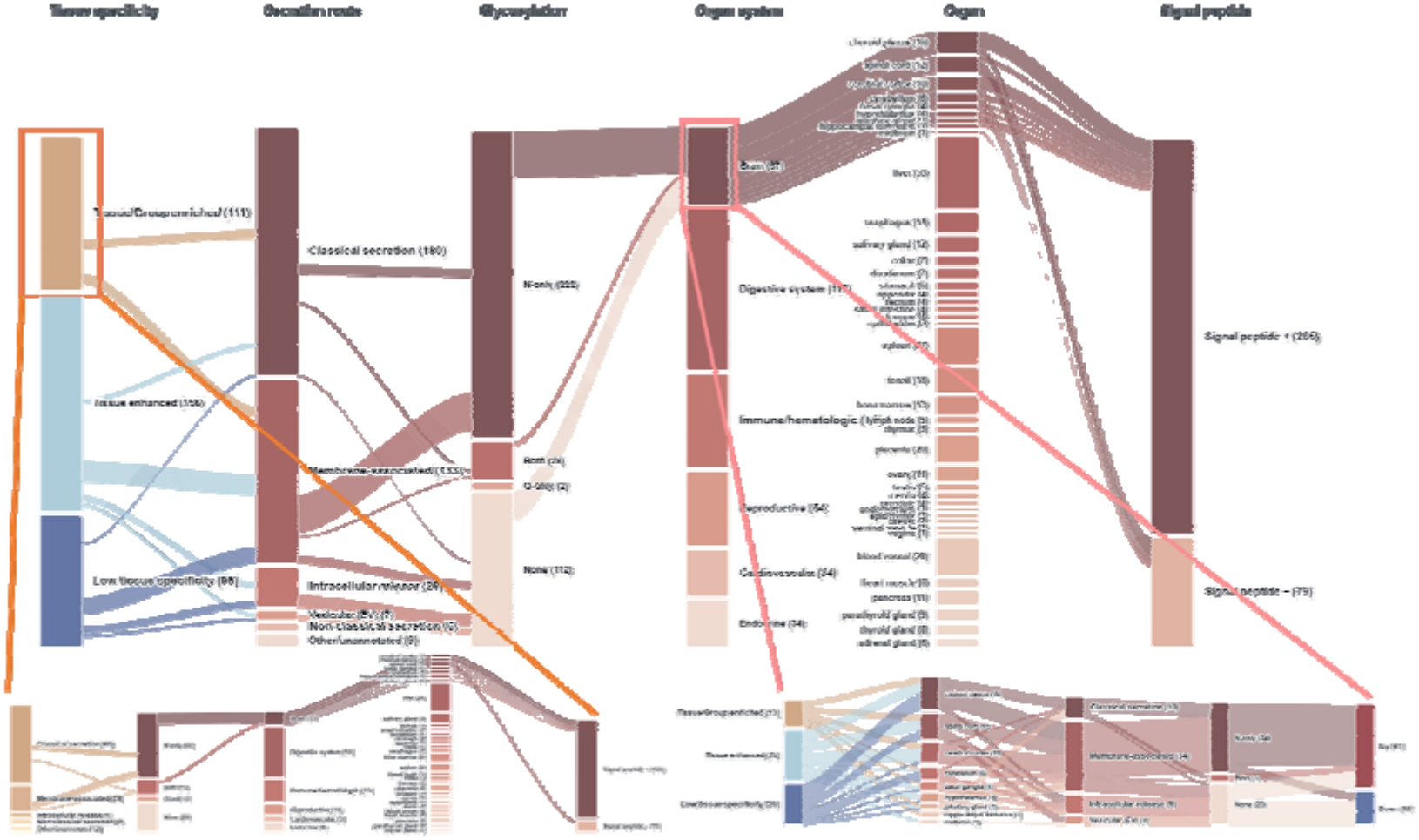
Tissue origin, secretion characteristics, and molecular features of the differential proteins. Tissue specificity: 111 proteins were tissue- or group-enriched, 158 were tissue-enhanced, and 95 showed low tissue specificity. Secretion route: 180 proteins followed the classical secretory pathway, 133 were membrane-associated, 29 were linked to intracellular release, and smaller numbers were associated with vesicular or non-classical secretion. Glycosylation and signal peptide: 222 proteins were N-glycosylated, and 285 contained a signal peptide. Organ system distribution: The largest numbers of DPs were associated with the digestive system (117 proteins) and the brain/central nervous system (57 proteins), followed by immune/hematologic, reproductive, cardiovascular, and endocrine systems. The lower panels provide detailed enlarged views focusing on the brain-derived proteins (n=57) and the relationships among tissue specificity, secretion routes, and organ origins, highlighting the prominent contribution of both digestive- and brain-associated proteins to the urinary proteomic changes observed in pIGD.

### Evaluation of a Candidate Urinary Protein Panel

A core five-protein panel (CCDC126, DGCR2, FZD4, EFEMP2, and ICAM2) was selected within a nested leave-one-out cross-validation framework. Three additional literature-supported proteins (TFF3, GRN, and CPZ) were incorporated to form an extended eight-protein panel. Individual expression profiles of these eight proteins showed directionally consistent differences between the pIGD group and the control group (**Figure 5A**). Nested cross-validation yielded an internal area under the receiver operating characteristic curve (AUC) of 0.886 for the core five-protein panel and 0.929 for the extended eight-protein panel (**Figure 5B**). These performance estimates are internal to the present cohort and require external validation.

**Figure 5.**
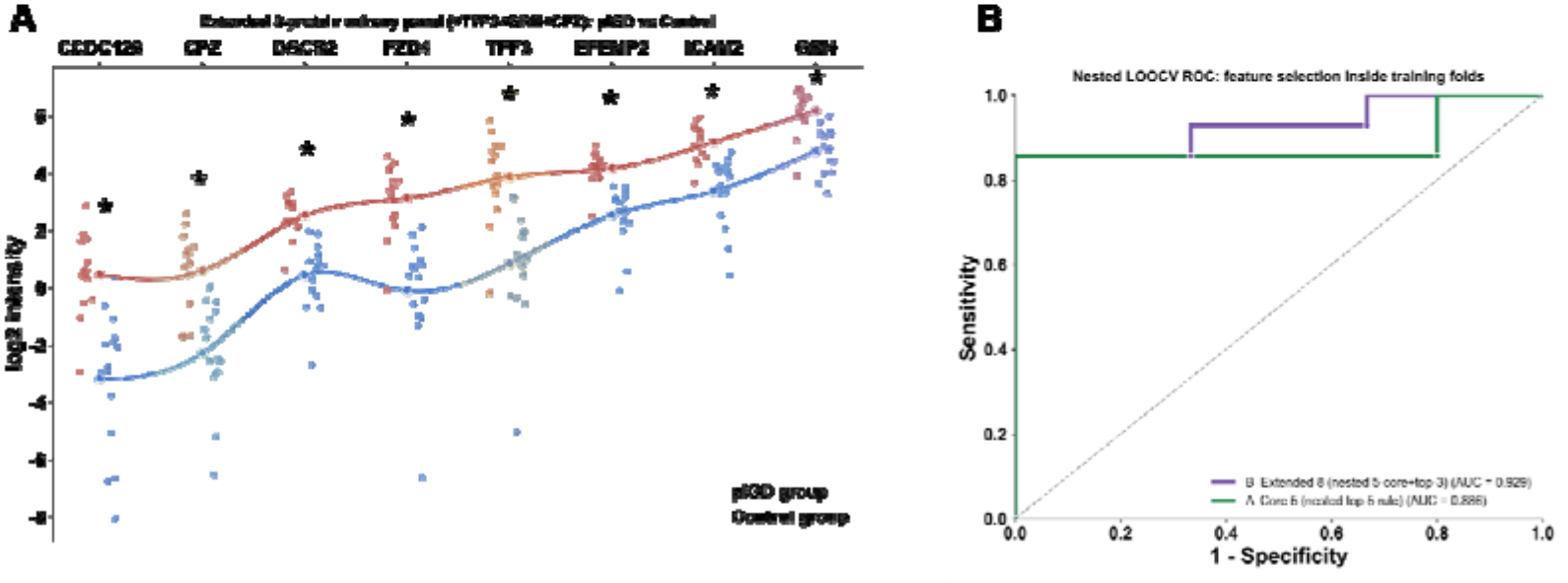
Diagnostic performance of the candidate urinary protein panel. (A) Log - normalized intensities of the eight selected panel proteins in the probable IGD group (red) and the control group (blue). Each point represents the mean value of three technical replicates from an individual urine sample. Solid lines indicate group-wise local regression curves with 95% confidence bands. The proteins shown are CCDC126, CPZ, DGCR2, FZD4, TFF3, EFEMP2, ICAM2, and GRN. (B) Receiver operating characteristic (ROC) curves derived from nested leave-one-out cross-validation (LOOCV), with feature selection performed inside each training fold. The core five-protein panel achieved an internal AUC of 0.886 (green), while the extended eight-protein panel achieved an internal AUC of 0.929 (purple).

## Discussion

This exploratory study presents the first urinary proteomic characterization of young adults with probable IGD. Using label-free data-independent acquisition mass spectrometry, we quantified 2,281 protein groups and identified 437 differential proteins (DPs) at a nominal significance threshold, the majority of which were upregulated. These DPs were enriched in pathways related to extracellular matrix organization, Wnt signaling, axon guidance, and immune processes. Notably, all three members of the trefoil factor family (TFF1, TFF2, and TFF3) showed coordinated upregulation, raising the possibility of gut–brain axis involvement.

Among the 437 urinary DPs, 30 were supported by direct or closely related literature linking them to addiction, neuroinflammation, psychiatric susceptibility, neurotrophin signaling, or gut–brain axis biology (Supplementary Figure S2A). A notable observation was the coordinated upregulation of all three trefoil factors (TFF1, log_2_FC = +3.77; TFF2, log_2_FC = +3.12; and TFF3, log_2_FC = +3.03). These mucosal peptides have previously been implicated in blood–brain barrier permeability and neurotrophic signaling involving the BDNF–ERK–CREB pathway [29,30,34–36]. Their coordinated elevation in the present study may reflect a compensatory mucosal or neuroprotective response. This finding is also consistent with the enrichment of digestive-system-associated proteins observed in the tissue-origin analysis, providing a potential link between mucosal biology and the urinary proteomic alterations associated with excessive gaming.

Within the neural plasticity category, several proteins associated with reward-circuit function and neurodevelopment were upregulated. These included the Wnt receptor FZD4 (log_2_FC: +3.22) and the lipoprotein receptor-related Wnt co-receptor VLDLR (+1.94) [37]; proteins encoded by genes implicated in schizophrenia or autism spectrum disorder (ASD) susceptibility, including DGCR2 (+2.09), CPZ (+2.65), and NTNG1 (+2.12) [38,39], CADM1 (+0.86), which has been linked to neurodevelopmental and psychiatric phenotypes [40]; and IL1RAP (+1.80), which has been implicated in neuroimmune signaling [41]. Additional proteins included ACAN (+1.13), a component of perineuronal nets, and NPTX2 (+1.24), which is involved in synaptic remodeling and pruning [42,43], and the depression-linked EPO-receptor partner EPHB4 (+1.34) [44]. CXCL12/SDF-1 (+1.98), a chemokine involved in dopaminergic neurogenesis and neuronal signaling, was also elevated [45]. These findings suggest that the urinary proteomic signature includes several proteins associated with neurodevelopment, synaptic organization, and neuroplasticity.

The neuroinflammation and innate immunity category was represented by increased levels of PGLYRP1 (+2.33), IL6R (+2.16) [46], CSF1R (+1.98) [47], and CD163 (+1.15) [48]. Other relevant proteins included the immune checkpoints LAG3 (+1.58) [49] and CD160 (+2.66), the neurotrophin receptor NGFR/p75NTR (+1.34), the mood/lysosome-associated regulator GRN (+1.39), the adhesion molecule ICAM2 (+1.71), and the nicotinic acetylcholine receptor modulators SLURP1 (+1.22) and LY6H (+1.40). In contrast, three lysosomal storage-associated proteins (GNS, GLB1, and SGSH) and the myelination-related protein BCAS1 (−1.97) were downregulated, indicating changes in the opposite direction [50]. Taken together, these 30 literature-supported proteins broadly mapped onto three functional themes—neural plasticity, neuroinflammation and innate immunity, and gut–brain/mucosal signaling—which were also represented in the unbiased functional enrichment analysis. This convergence provides additional biological context for the observed urinary proteomic alterations, although the underlying mechanisms remain to be established.

An additional 43 DPs were supported primarily by pathway annotations or by studies in related neuropsychiatric, vascular, or coagulation contexts, rather than by direct evidence linking them to addiction (Supplementary Figure S2B). Within the Wnt and neural plasticity category, the secreted Wnt antagonist FRZB/sFRP3 [51], the long-term potentiation (LTP)-associated receptor FZD7 [52], the Williams-syndrome Wnt receptor FZD9 [53], the neural-crest sheddase ADAM19 [54] and the astrocyte-derived synaptogenic factor THBS1 [55] extended the Wnt–neural signalling theme anchored by FZD4, although their individual links to addiction remain indirect. The extracellular matrix (ECM) and cell-adhesion category included MMP2, which has been implicated in blood–brain barrier disruption [56], and CNTN1, a component of paranodal cell-adhesion complexes [57]. Innate immune signaling was further represented by the natural killer (NK) cell receptor KLRK1/NKG2D [58], the microglial T-cell activator IL1R1 [59], the hippocampal interferon receptor IFNAR1, which has been linked to anxiety-related phenotypes [60], and the NK co-stimulatory receptor CD226/DNAM-1 [61]. Two circulating inflammatory proteins, F2/thrombin and KNG1, are consistent with a link between the urinary proteomic changes and the thrombin–kinin inflammatory axis [62,63]. Among the downregulated proteins, the iron-handling proteins FTL and FTH1 [64–66], together with the lysosomal hydrolase GLA [67] and the acid ceramidase ASAH1 [68,69], are consistent with the enrichment of module D2 in iron homeostasis, sphingolipid metabolism, and lysosomal function. In addition, the extracellular vesicle marker CD63 [70] and the frontotemporal dementia(FTD)- associated ESCRT-III component CHMP2B [71] raised the possibility of altered extracellular vesicle biogenesis or trafficking..

The remaining five proteins had no established direct links to addiction in the available literature. CTHRC1 [72,73] and DLK2 [74,75] have been associated indirectly with neurodevelopmental or anxiety-related phenotypes in experimental models. CCDC126 was recently reported as a plasma marker associated with cadmium-related anxiety [76], whereas MSMB [77] and CRISP3 [78] remain functionally less characterized in the context of neuropsychiatric disorders. These five proteins, together with proteins that showed nominal statistical significance but did not meet the FDR threshold, should therefore be regarded as exploratory candidates. Their potential relevance to addiction-related biology requires further investigation and targeted validation in independent cohorts.

Several limitations should be considered. First, this exploratory study included only 29 participants (14 with pIGD and 15 controls) from a single centre, so the reported effect sizes and between-group separation are likely to be sensitive to sampling variation. Second, participants were classified solely based on an Internet Addiction Test score ≥60, a daily gaming time of 7–9 hours, and self-reported distress during abstinence; a comprehensive assessment against the full DSM-5 or ICD-11 criteria was not performed, and the cohort can therefore only be regarded as a pIGD group rather than a clinically diagnosed one. Third, all participants were young adults recruited in China, and the findings may not generalise to other populations or to clinically diagnosed cohorts. Fourth, differential proteins were defined by a nominal *p-value* threshold without FDR correction, and technical replicates were averaged before analysis; both choices perhaps increased the risk of false-positive candidates. Fifth, all performance estimates derive from internal nested leave-one-out cross-validation within the same cohort and, despite feature selection being performed within each training fold, are likely to be optimistic. The AUC values reported here are therefore internal, hypothesis-generating estimates rather than evidence of diagnostic accuracy.

Despite these limitations, the present work demonstrates the feasibility of using a completely non-invasive sample type to explore molecular alterations associated with excessive gaming. The enrichment of neuroimmune, extracellular-matrix, and gut-related pathways offers hypothesis-generating leads for future research. Larger multi-center studies that employ rigorous clinical diagnosis according to DSM-5 or ICD-11 criteria, stricter statistical thresholds, and independent targeted validation will be essential to determine whether any of the candidate proteins identified here have genuine biomarker potential.

In conclusion, urinary proteomics reveals distinct molecular signatures in young adults with pIGD. While the current results are preliminary, they support further investigation of non-invasive biomarkers for problematic gaming addiction behavior.

## Authors’ contribution

X.P. writing, formal analysis; M.Y. investigation, sample collection and preparation, MS analysis; Y.G. methodology, supervision; Y.L. co-writing, proofreading and interpreting results.

---

**Figure S1.**
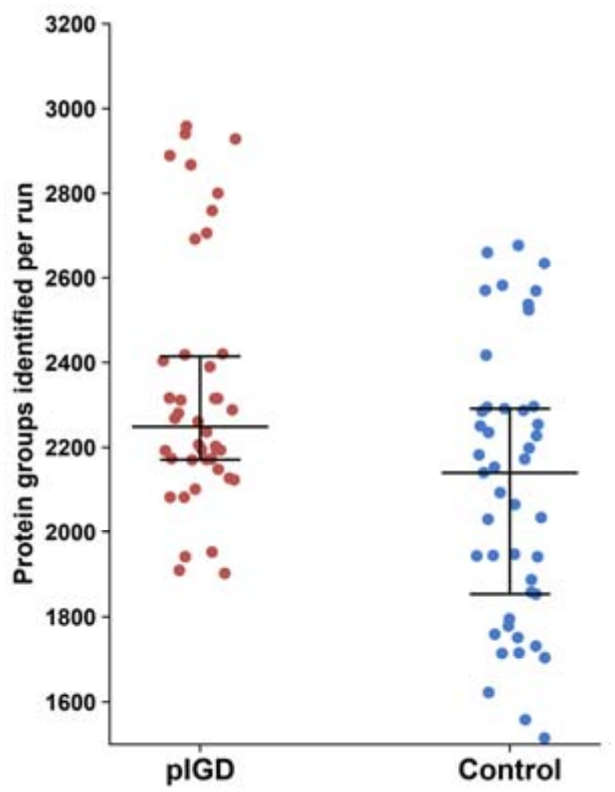
Protein identification across all DIA-NN acquisitions. Scatter plot showing the number of protein groups identified in each LC–MS/MS run for the probable internet gaming disorder group (n = 42 runs from 14 participants, red) and the control group (n = 45 runs from 15 participants, blue). Horizontal black bars denote the median; vertical bars span the interquartile range (IQR). The median identifications were 2,248 (IQR 2,170–2,414) for pIGD group and 2,140 (IQR 1,853–2,291) for control group.

**Figure S2.**
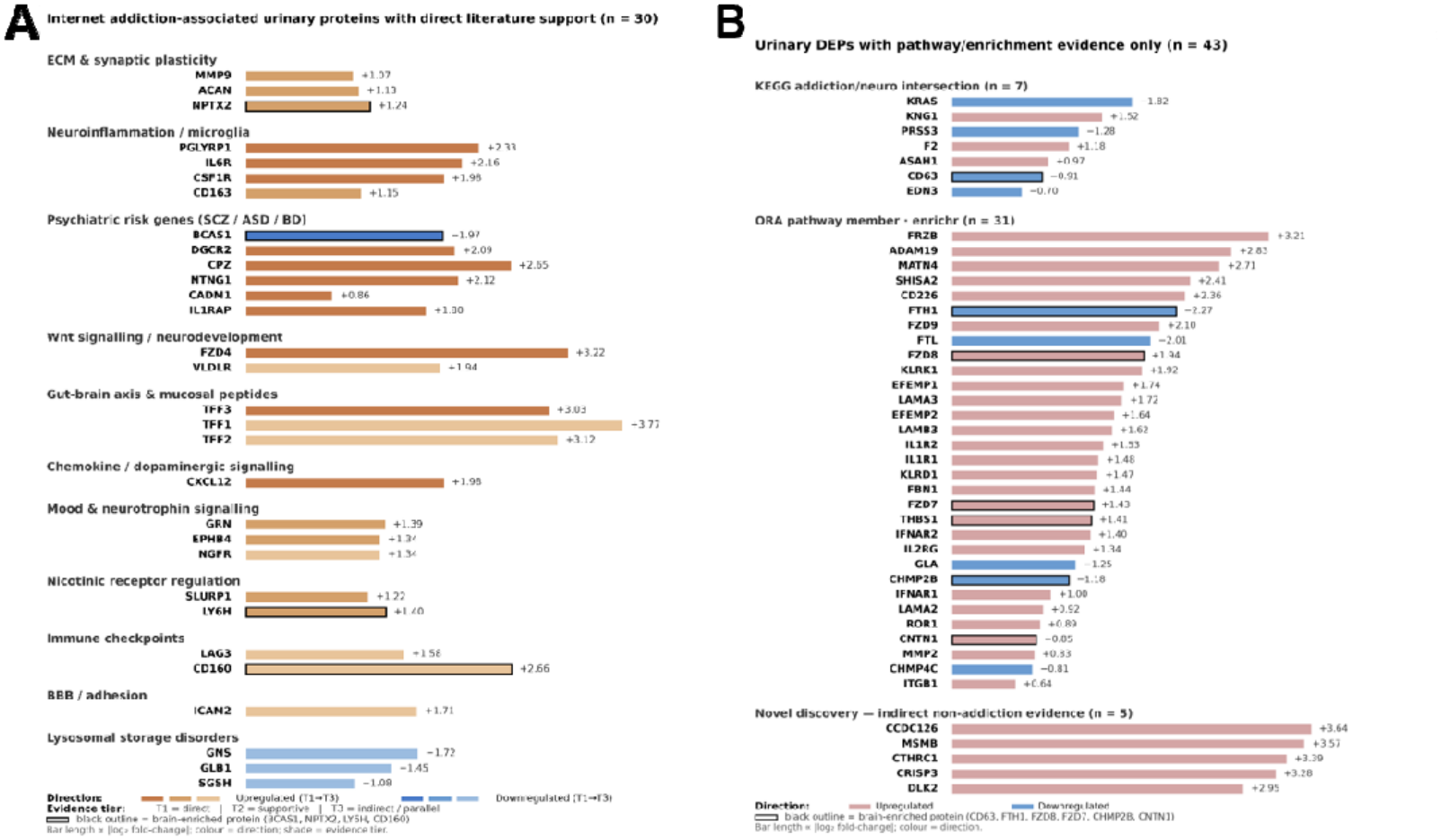
Literature and pathway evidence supporting the 73 prioritized DPs. (A) 30 DPs with direct or near-direct literature support for internet gaming disorder, addiction-related neurobiology, neuroinflammation, psychiatric risk, neurotrophin signaling or gut–brain axis biology. Points are colored by evidence tier (T1=direct addiction evidence; T2=supportive neuropsychiatric evidence; T3=indirect/parallel evidence). (B) The remaining 43 DPs were supported only by KEGG addiction/neuro intersection (n=7), represented pathway membership (n=31), or novel discovery with no prior addiction literature (n=5). Bar length denotes **|**log (fold-change)**|** and color indicates direction (red=up-regulated in AG; blue=down-regulated). Full gene names, fold-changes, nominal *p-values*, evidence tier, and supporting references are listed in the underlying Supplementary Table S2.

